# Persistent but spatially and temporally varying IFN-*γ* responses of enterocytes in celiac disease before and after gluten avoidance

**DOI:** 10.64898/2026.12.07.771953

**Authors:** Kriti Agrawal, Fengrui Zhang, Shakila A. Taleb, Luke Debenham, Ruiqi Li, Yilei Qin, Alyssa M. Blaise, Leonel Rodriguez, Liza Konnikova, Andrew J. Martins, Marie E. Robert, Yuval Kluger, Richard A. Flavell, Jordan S. Pober, Esen Sefik

## Abstract

Celiac disease (CeD) is a pathological adaptive immune response to gluten that affects duodenal enterocytes. A gluten-free diet (GFD) is the only current treatment, yet many patients have incomplete clinical, histologic, or molecular recovery. In active disease, IFN-*γ*-producing intraepithelial cytotoxic T lymphocytes mediate enterocyte injury, but responses vary spatially with loss of villous cells but expansion of crypts. CosMX spatial transcriptomic analysis of duodenal mucosal biopsies from active (18), normal control (17) and GFD-treated (13) celiac patients, including twelve paired pre- and post-GFD samples, reveal an increasing magnitude of IFN-*γ* responses from crypt stem to transit-amplifying to villous absorptive cells with corresponding reduction in absorptive programs in active disease. Recovery after GFD showed incomplete restoration to epithelial states compared with providing an explanation and a therapeutic target for mucosal dysfunction.

## 1 Introduction

Celiac disease (CeD) is the one of the most common autoimmune disorders in the United States, affecting at least 1% of the population [1]. Ingestion of dietary gluten proteins in wheat, rye or barley triggers an adaptive immune response that causes both gastrointestinal and other symptoms throughout the body. There is a lack of therapeutics for CeD, with the only therapy being a gluten free diet (GFD). A gluten-free diet (GFD) can permit histological recovery, but the relationship between restored mucosal architecture and normalization of epithelial gene expression remains incompletely defined. CeD is diagnosed via a duodenal mucosal biopsy showing histologic changes of increased ratios of T cells to enterocytes within the villous epithelium, villous flattening, and crypt elongation. New approaches in imaging-based spatial transcriptomics have allowed for subcellular detection of transcripts and better annotation of cells. CeD is a disease that has clear changes in spatial morphology. In our study we aimed to better understand what cells are interacting together and how those interactions are changing in space, specifically how epithelial cells in the small intestine change with disease.

Very few published studies focus on the epithelium in active CeD, instead focusing on infiltrating CD45+ cells, plasma cells, or T cells specifically. Our previous work using scRNA-seq and one other work that focused on pediatric patients are among the limited publications that have captured the epithelium of CeD at a single cell level. Additionally, studies including treated patients consistently report incomplete normalization of immunocytes in the celiac duodenal mucosa on of patients on GFD, including tissue-resident CD8 T_RM_ clones, *TRBV28* and *γδ* repertoire skewing, and reduced natural IELs [2, 3, 4]. The limited epithelial single-cell data that is available (adult, *n <* 5 treated) suggests that progenitor/TA cell expansion and increased epithelial proliferation also persist despite histological remission [2]. Humoral responses also appear to resolve, disease-specific plasma cells have been shown to be short-lived and circulating TG2-specific B cells disappear [5, 6]. However, no single-cell study has profiled treated epithelium with adequate power or at subtype resolution, leaving open which epithelial states and which crypt–villus compartments retain the disease signature.

Here, we used CosMx spatial transcriptomics with targeted 6000 and whole-transcriptome panels to examine duodenal biopsies from patients with active celiac disease, patients on a GFD, and controls, including paired biopsies before and after dietary treatment. We also integrate this spatial data with our single cell RNA-sequencing data that captures epithelium in celiac disease. We report several key findings related to active CeD and to the effects of GFD.

## 2 Results

### 2.1 Spatial transcriptomics reveals epithelial and immune remodeling in active celiac disease

To generate a comprehensive spatial atlas of active CeD, we profiled duodenal diagnostic biopsies from patients with active CeD, controls, and follow-up biopsies from the same patients after initiation of a gluten-free diet (GFD), using the Bruker CosMx platform with the Human 6K Discovery Panel (6K) and the CosMx Human Whole Transcriptome Panel (WTX)(Fig. 1a). Overall, we profiled 18 active CeD biopsies (13 from the 6K cohort and 5 from the WTX cohort), 13 GFD biopsies (7 from the 6K cohort and 6 from the WTX cohort), and 17 control biopsies (12 from the 6K cohort and 5 from the WTX cohort). Twelve patients had paired active CeD and GFD biopsies (7 from the 6K cohort and 5 from the WTX cohort). All graded active celiac biopsies showed villous atrophy: Marsh-Oberhuber score 3a (n = 1), 3b (n = 6) and 3c (n = 10). On a GFD, 6 of 12 follow-up biopsies had returned to Marsh-Oberhuber score 0, while 6 showed persistent mucosal injury (Marsh-Oberhuber score 1 (n = 1) and Marsh-Oberhuber score 2 (n = 4), Marsh-Oberhuber score 3a (n = 1) and Marsh-Oberhuber score 3b (n = 1). All graded control biopsies had normal villous architecture (n = 17).

**Figure 1:**
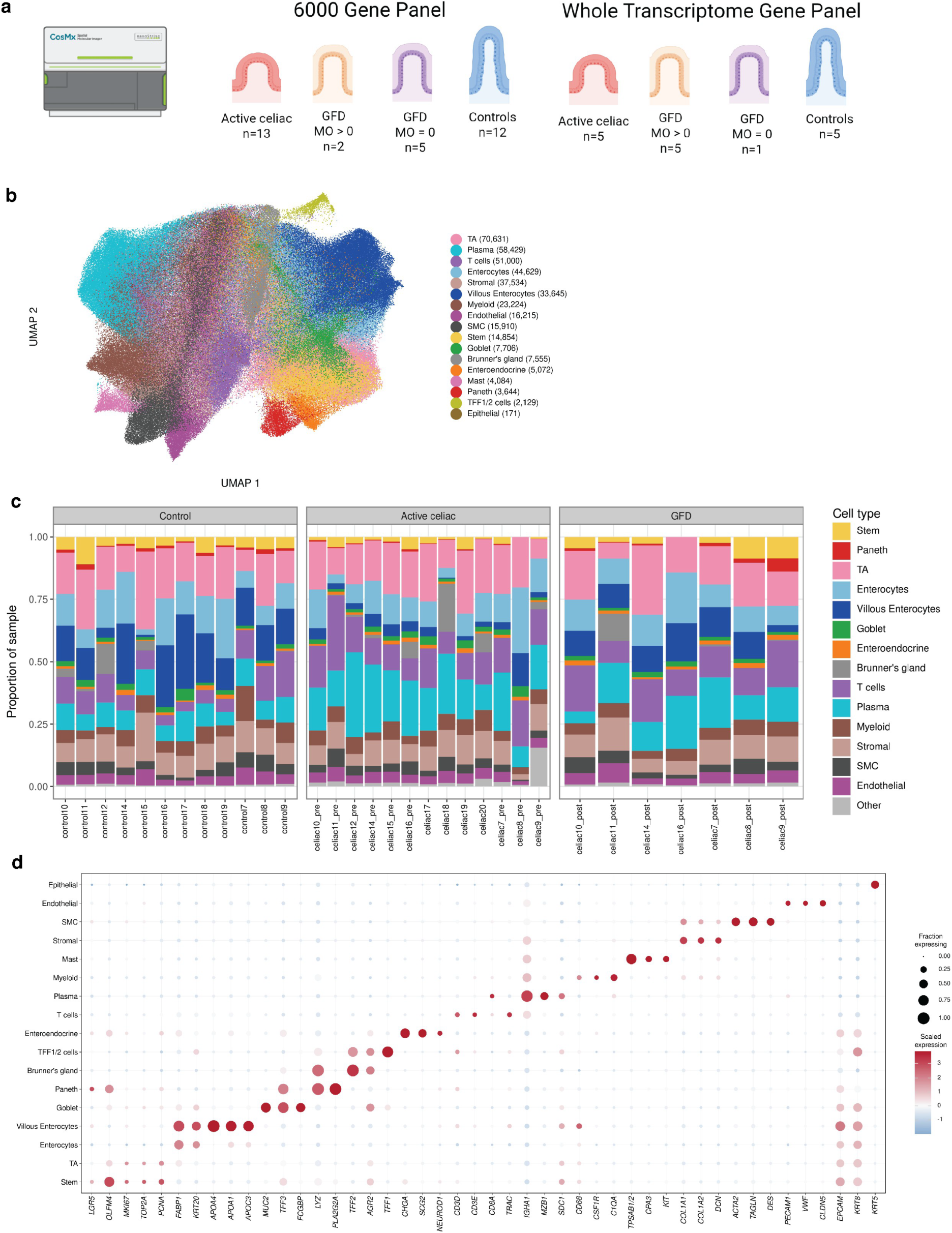
Study Design. **a**: Overview of the study design. Marsh-Oberhuber is abbreviated by (MO) **b**: UMAP visualization of the cells after filtering, colored by cell type **c**: Proportions of cells grouped by sample and conditions after processing. **d**: Dotplot of key cell type marker genes

Capturing the epithelium in scRNA-seq studies is difficult because it is difficult to separate and as a result few studies study the epithelium at a single cell level. Our previous work captured the epithelium and we found several key interactions between IELs and villous enterocytes in active CeD, specifically via T cell receptors for antigen and both HLA-B and HLA-E detected by proximity ligation assays [7]. Moreover, separating IELs from other T cells using scRNA-seq is difficult to do and is only an inference. Spatial transcriptomics provides an important context to CeD, first it provides spatial location of cells so we can better understand which cells are in close proximity. It also provides a more holistic view of the small intestine in disease capturing an entire slice of tissue rather than just cells that can survive the harsh digestion and suspension protocols in scRNA-seq. One other study has looked at the disease spatially but not at a subcellular level where developmental trajectories can be tracked [2].As one of the first subcellular-resolution spatial studies of active CeD, we optimized cellular segmentation on the AtoMx platform, and exported flat files for downstream analysis using the scanpy and squidpy ecosystem [8, 9]. After filtering and quality control, we profiled 484,361 cells and 218.2 million transcripts in our 6k cohort. A median of 230 genes per cell was detected in the 6K cohort. At a whole transcriptome level, we profiled 202,742 cells and over 103.7 million transcripts and we were able to identify most of the cell types we identified at a 6000 gene level and we were also able to more cleanly label some subpopulations as well (Fig. S1a,b,c). While the whole transcriptome panel benefited from increased coverage of the genome, we found a decreased depth of coverage. In the WTX cohort a median of 302 genes per cell was detected. Although the WTX panel yielded slightly more transcripts per cell, these were distributed across three times as many targets, so per-gene sensitivity on shared genes was about half that of the 6K panel. Its background was three-fold lower, and the two panels resolved a similar number of cell-type-specific genes (491 and 495 of 6,115 shared genes).

Data were denoised with BiPCA and Leiden-clustered, and cluster identities were assigned using canonical marker genes for most cell types (Fig. 1d) [10]. Stem cells were distinguished from TA cells using *OLFM4* expression and distance threshold from 40µm from Paneth cells. Low quality clusters were removed. We recovered the major epithelial, stromal, and immune populations of the duodenum, including stem cells, transit-amplifying (TA) cells, enterocytes, mature *APOA4* + enterocytes, goblet cells, and Paneth cells, as well as a large fibroblast population and immune populations of plasma cells and macrophages (Fig. 1b). Cell segmentation in the densely packed duodenal epithelium is imperfect, and intraepithelial lymphocytes (IELs) wedged between enterocytes are only partly resolved as discrete cells. We therefore identified IELs by position, as segmented T cells whose neighborhood was predominantly epithelial, and some IEL-derived transcripts are likely assigned to neighboring enterocytes. To limit the impact of this, we quantified local T-cell content at the transcript level independently of segmentation and confirmed that epithelial interferon and MHC class II signals persisted in enterocytes containing no T-cell transcripts and after regressing out T-cell marker expression. In active CeD, T cells increased as a share of all cells in the 6K cohort, with the same trend in the WTX, and TA cells tended to make up a larger share of the epithelium in both cohorts. In our previous work, we found clear expansion of *IFNG* expression of CD8+ TCR*αβ* and TCR*γδ* T cells in CeD [7]. We also saw an increase in abundance of crypt progenitor cells [7]. CosMx lacked the resolution to separate between CD4 and CD8 T cells in duodenal tissue but active CeD is known to have an infiltration of leukocytes [11]. Crypt hyperplasia is a hallmark of CeD so increased stem and TA cells is consistent with current understanding of the disease [12]. We also noticed a marked decrease in villous enterocytes and Paneth cells in active CeD that were largely recovered after a GFD (Fig. S2). Villous atrophy is another hallmark of CeD and is consistent with the loss of villous enterocytes we see in CeD. The effects of CeD on Paneth cells is still not well understood, but some studies have suggested that Paneth cells decrease as a consequence of disease [12]. At WTX resolution we saw similar trends to the 6k dataset, specifically a reduction in IgG plasma cells and increase in enterocytes in GFD as compared to active CeD (Fig. S1b, Fig. S2). We also faced the same issue of cellular segmentation here, where while we were able to identify a population of T cells, villous enterocytes and other epithelial populations do have some T cell markers and likely do contain some IELs (Fig. S1c).

### 2.2 Crypt hyperplasia is associated with spatial expansion of WNT-responsive and proliferative epithelial compartments

Crypt hyperplasia and villous flattening are hallmarks of active CeD, so we first examined these architectural changes in our spatial data. We used Paneth cells as crypt-base anchors; on the 6K panel these were separated from Brunner’s gland cells by *PLA2G2A* expression. We measured each epithelial cell’s distance from the nearest anchor within its section, restricting analyses to 0–400 µm, beyond which distance no longer reliably tracks the crypt–villus axis. In controls, this window spanned the crypt and most of the villus. Moreover, this is consistent with the average intestinal villous in humans which is between 400µm and 1000µm [13]. We saw a clear change in the gradient of cell type composition and also in key cell type markers as as we move up the crypt and transition from stem cells, to TA cells, to enterocytes, and finally to terminal villous enterocytes (Fig. 2a,b). A hallmark is of CeD is crypt hyperplasia, where the crypts enlarge in active CeD. Here, we defined crypts as stem cells and TA cells and compared ratios of villous compromised of enterocytes and villous enterocytes from the crypt base using Paneth cells anchors. We then defined crypt–villus units around each crypt anchor and measured the ratio of crypt cells (stem and TA) to villus cells (enterocytes and villous enterocytes). Sections not oriented properly histologically along the crypt–villus axis were excluded. The crypt to villus ratio was higher in active CeD than in controls (6K: 3.8 vs 0.8, p = 0.0003; WTX: 4.3 vs 0.8, p = 0.016)(Fig. 2c). In GFD, we found this ratio mostly resolved and at control levels (Fig. 2c). It rose with Marsh-Oberhuber grade (*ρ* = 0.85, p *<* 0.0001), largely reflecting the differences between Marsh-Oberhuber 0 and Marsh-Oberhuber 3 graded biopsies (Fig. 2d). Maps of the anchors and analyzed regions for every section are shown and they match the structure of the villous well (Fig. 2).

**Figure 2:**
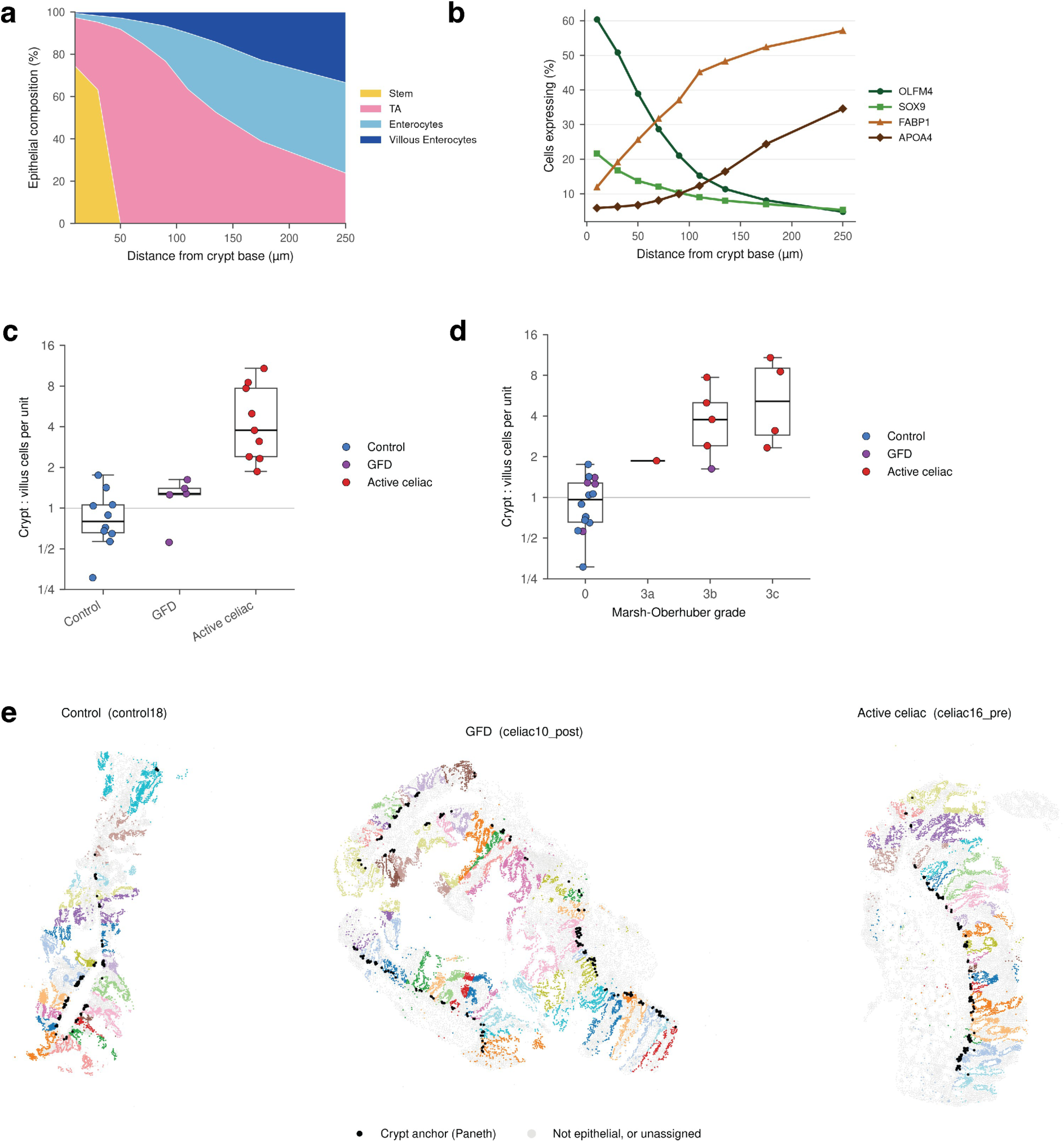
Mapping crypt to villous axis spatially in the 6k cohort. **a**: Composition of the epithelium from crypt base to range of 250um away. **b**: Plot of percentage of cells expressing key epithelial markers based on distance from crypt base. **c,d**: Crypt:villus ratio. Ratio of crypt (Stem + TA) to villus (enterocyte) cells within each crypt–villus unit, summarized as the median per section (log2 scale). (c) By condition: control (n = 10), GFD (n = 5) and active CeD (n = 9). Active CeD vs control, p = 0.0003; GFD vs control, p = 0.31 (Mann–Whitney). (d) By Marsh-Oberhuber grade (n = 24): Spearman *ρ* = 0.85, p *<* 0.0001. **e**: Representative spatial plots showing crypt anchors and areas considered when calculating the crypt to villous ratio.

WNT signaling is concentrated in the crypt and BMP signaling in the villus [14]. On both panels, WNT target genes declined from the crypt base as expected, whereas BMP targets were not reliably measurable and were not analyzed further. In active CeD, WNT-responsive territory extended further along the axis than in controls (median 62 vs 42 µm in the 6K and 60 vs 43 µm in the WTX; p = 0.003 across cohorts, stratified permutation test), without increased WNT activity at the crypt base. Cell-cycle programs followed the same pattern: G2/M activity extended about twofold further from the crypt base in active CeD (184 vs 87 µm in the 6K, p = 0.0002; 123 vs 63 µm in the WTX, p = 0.008; exact permutation tests), with little or no increase in peak cycling activity in the 6K and a small increase in the WTX (7%, p = 0.04). More of the axis was cycling, rather than cells cycling more intensely. Normalized to crypt length, the WNT and cycling zones did not differ significantly from controls.

### 2.3 Active CeD induces spatially organized interferon-associated transcriptional changes in the intestinal epithelium

Next, we performed pseudobulk differential expression (DE) analysis across all cell types in active CeD compared to controls. The largest changes were in epithelial populations specifically villous enterocytes in active CeD (Fig. 3a). When looking into the pathways that represent the differential expression in villous enterocytes in active CeD versus control, we found several pathways related to antigen presentation, interferon response, and innate immune response (Fig. 3b). Downregulated pathways were primary related to key functions of villous enterocytes including intestinal absorption (Fig. 3c). We then compared our spatial differentially expressed genes to our published scRNA-seq data and found concordance in several key genes in both our 6k and WTX cohort (Fig. 3d). Specifically, we saw consistent upregulation of *HLA-E*, *IRF1*, and *STAT1* among other interferon related genes upregulated in TA, enterocytes, and villous enterocytes suggesting IFN-*γ* maybe driving the changes we see the epithelium of active CeD and these changes appear to increase along the crypt to villous axis (Fig. 3d).

**Figure 3:**
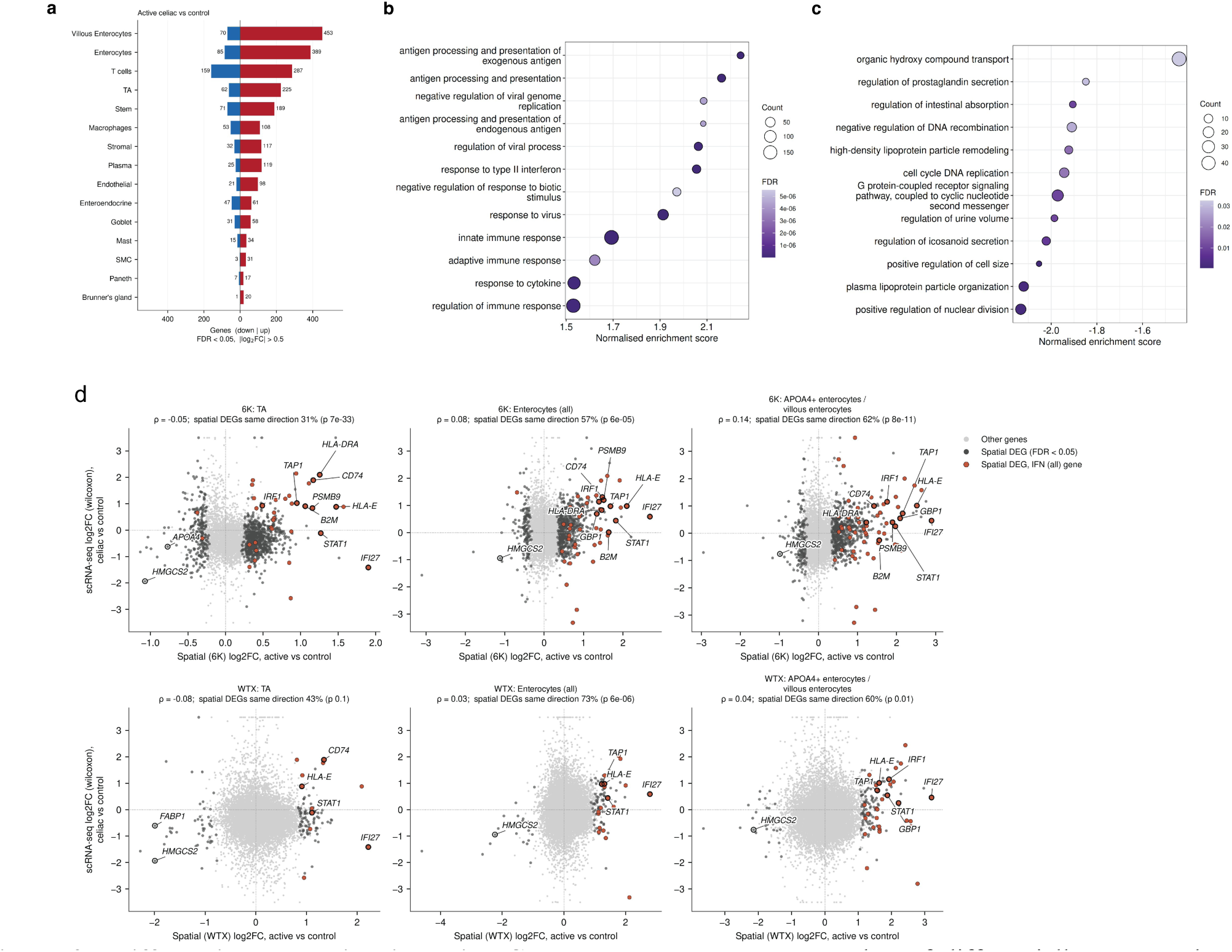
Differential expression in active CeD versus controls. **a**: Number of differentially expressed genes for each cell type. **b**: GO pathway analysis of upregulated genes in villous enterocytes when comparing active celiac and control. **c**: GO pathway analysis of downregulated genes in villous enterocytes when comparing active celiac and control. **d**: Concordance comparsion of key genes in scRNA-seq data and spatial data.

After establishing confidence that we can map the crypt to villous axis, we wanted to look specifically into interferon stimulated genes in active CeD because many of the pathways that we saw were related to interferon response. To do so we first curated a list of genes corresponding to interferon stimulation encompassing type I, type II, and type III curated from known pathway biology, but not specific to the small intestine or CeD. We saw a clear increase in score for interferon related genes in active CeD (Fig. 4a). Existing IFN-*γ*-stimulated gene signatures have not been well characterized in epithelial cells, and their effects may vary by cell type. Therefore, we needed to establish a small intestinal epithelial cell-specific direct IFN-*γ* response signature. To specifically characterize the effects of IFNG on human small intestine, we treated small intestinal organoids with *IFNG*. RNA-seq from these organoids revealed a list of IFNG responsive genes specific to the small intestine and many of these genes were significantly increased in active CeD versus control data and these changes were more pronounced in enterocytes and villous enterocytes. A study was done that specifically characterized the effects of *IFNG*, where these organoids were treated with *IFNG*. RNA-seq from this study revealed a list of *IFNG* responsive genes specific to the small intestine and many of these genes were significantly increased in active CeD versus control data and these changes were more pronounced in enterocytes and villous enterocytes (Fig. 4b). When looking at differential expression analysis results from these individual genes, we saw a significant increase in a majority of these genes in active CeD (Fig. 4c).

**Figure 4:**
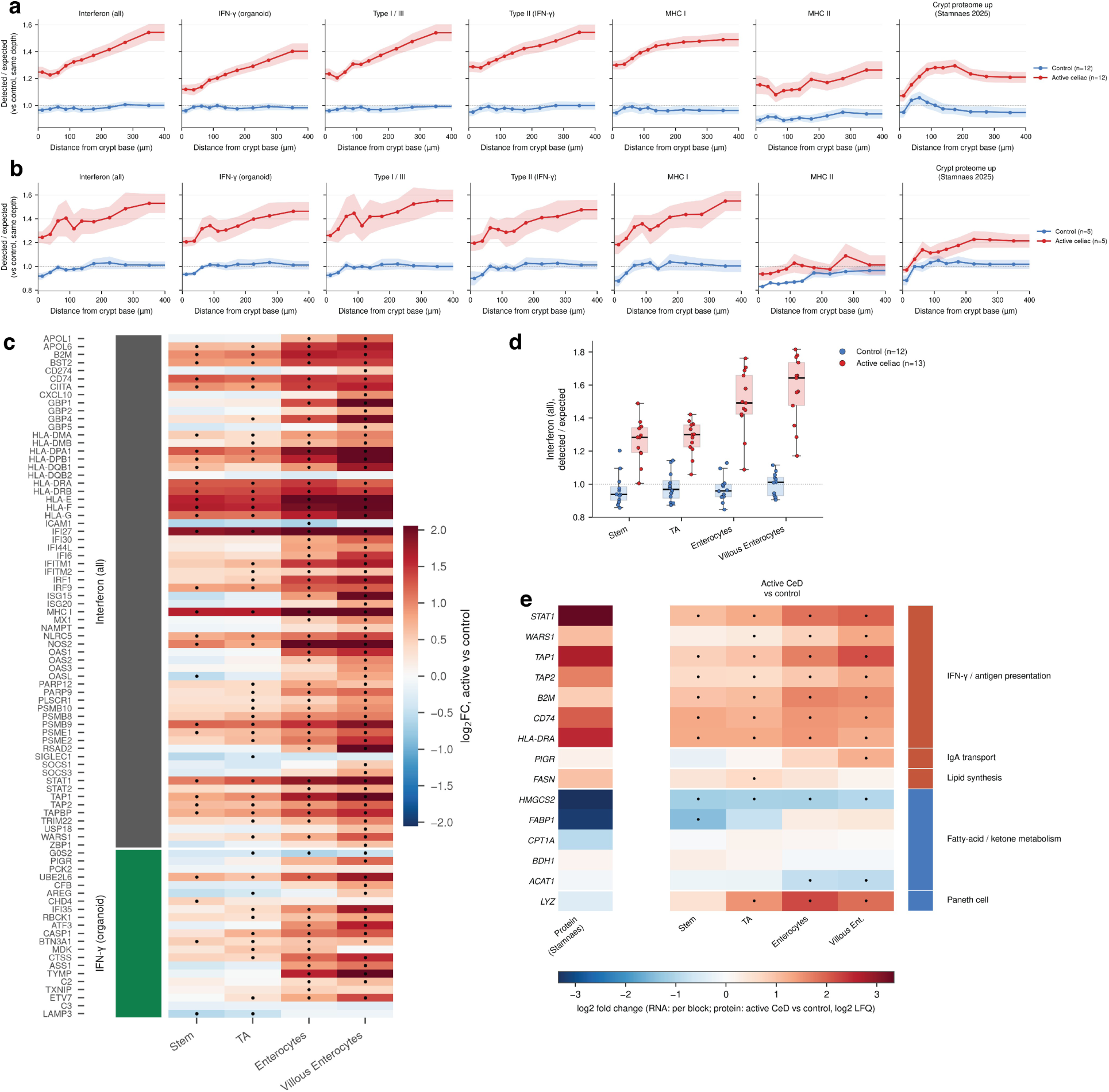
**IFN-stimulated gene expression in active CeD and controls. a,b**: Interferon, MHC, and crypt proteome-derived module scores along the crypt–villus axis in the 6K (**a**) and WTX (**b**) cohorts. Depth-adjusted scores are shown for epithelial cells (stem cells, TA cells, enterocytes, and villous enterocytes) as a function of distance from the nearest Paneth cell. Scores represent the number of module genes detected relative to the number expected in a control cell of the same type and transcript depth (1.0 = control, dotted line). Lines show the mean *±* SEM of per-patient medians: 6K, control (*n* = 12) and active CeD (*n* = 12); WTX, control (*n* = 5) and active CeD (*n* = 5). **c**: Interferon and MHC gene expression by epithelial cell type in the 6K cohort. Colors indicate log_2_ fold change in active CeD versus controls from pseudobulk differential expression analysis (edgeR, adjusted for slide). Rows show genes from the interferon (all) and IFN-*γ* organoid modules with an absolute log_2_ fold change *>* 0.5 in at least one comparison. Dots indicate FDR *<* 0.05; gray indicates unavailable differential expression estimates. **d**: Depth-adjusted interferon (all) scores by epithelial cell type in the 6K cohort. Each point represents one patient’s median score across cells: control (*n* = 12) and active CeD (*n* = 13). Boxes show the median and interquartile range; the dotted line indicates the control reference value of 1.0. **e**: Comparison of selected protein changes reported in CeD crypts by Stamnaes et al. with corresponding RNA changes across epithelial cell types in this study. Colors indicate log_2_ fold change in active CeD versus controls for protein abundance (left column) and RNA expression (remaining columns). Genes are grouped by biological function.

Recently, Stamnaes et al showed that IFNG protein drives crypt hyperplasia in active CeD. They found that crypt hyperplasia is an active program in the stem cell compartment and not only a mechanism to compensate for epithelial cell death at the tip of the villous [12]. Moreover, their work supports the model for crypt hyperplasia where T cells are providing IFNG to the stem cell niche and causing crypt hyperplasia [12]. We compared the gene expression in our study to the proteins that they identified as upregulated and downregulated, and we found some proteins that matched transcriptionally and we found that many of these proteins had expression that extended beyond just the crypt (Fig. 4e, Fig. S3).

Since T cells are primarily producers of *IFNG*, we wanted to better understand potential interactions between T cells and epithelial populations and a donor-aware manner using MultiNicheNet [15]. MultiNicheNet ranked *IFNG* as the top upstream regulator of genes upregulated in the villous epithelium in active CeD. It also predicted potential interactions between *IFNG* and *IFNGR1* between IELs in the villous to epithelial cells. Interestingly many of lamina propria T cell interactions were related to *TNF* and *LTB*. Some studies have suggested that *IL15* plays a key role in villous flattening and epithelial death, to investigate this we wanted to see if we find any *IL15* in our dataset and where it was located [16]. We did not find *IL15* differentially expressed in any region or condition (Fig. S4).

## 3 Discussion

Spatial transcriptomics of diagnostic and follow-up duodenal biopsies identified epithelial remodeling in specific zones of the crypt to villous axis in CeD and incomplete recovery after GFD. Active CeD exhibited an expansion of WNT-responsive and cycling epithelial programs in the crypt and increasing interferon-associated responses near differentiated villous enterocytes, along with reduced expression of absorptive genes. Following GFD, histologic epithelial recovery varied among the patient samples. The biopsies that were not healed completely histologically retained some of inflammatory signatures found in active CeD like crypt hyperplasia. The biopsies that appeared histologically normal recovered in the crypts but still showed residual interferon-associated transcriptional modules in differentiated villous enterocytes. This suggests that recovery of muscoal histology and immune-epithelial transcriptional programs do not fully correlate after a GFD.

Crypt hyperplasia in active CeD was associated with an extension of WNT-responsive and cycling-cell zones farther from the crypt base, without a large change in peak program activity. After normalization to crypt length, we found that each domain was a similar proportion of the crypt rather than an expansion of a specific group of cycling cells. This finding provides spatial insight into changes in crypt hyperplasia that occur in active CeD. Stamnaes et al. demonstrated that IFN-*γ* can directly induce crypt hyperplasia and metabolic reprogramming through epithelial IFN-*γ* receptor signaling [12]. Our observations complement that mechanistic work by defining the spatial extent of WNT-responsive and proliferative programs in human biopsies. However, transcriptional scores alone do not establish cell-division rates or the causal relationship between WNT signaling, interferon responses, and crypt elongation.

We found varying epithelial response in the crypt to villous axis in active CeD. Programs related to interferon and antigen-presentation were highest in differentiated villous enterocytes, while there was a reduction in absorptive programs. This pattern extends our previous observations of IFN-*γ*-associated signaling and increased HLA expression in villous enterocytes in active CeD [7]. Mapping these responses across different epithelial populations and physical distance from the crypt base allows us to better understand where these responses are localized in the small intestine. The location of and where an epithelial cells is in the differentiation status appears to also modulate disease response.

Where IFN-*γ*-producing cells are located may also influence to differences in response to disease. Gluten-reactive CD4+ T cells in the lamina propria and cytotoxic intraepithelial lymphocytes can both provide IFN-*γ*. Our previous work identified intraepithelial cytotoxic T cells as a prominent local source in active CeD, whereas proximity of lamina propria CD4+ T cells to the crypt has been proposed to facilitate cytokine effects on crypt epithelium ([12, 7]). These sources could therefore contribute to different aspects of epithelial remodeling.

Moreover, IL-15 has been implicated in CeD pathogenesis, but we did not detect differential expression of *IL15* in active CeD. However, our spatial transcriptomic measurements do not resolve isoform-specific expression or establish whether IL-15 protein abundance differs between conditions.

Gene trajectory analysis identified reduced expression of mature enterocyte programs involved in nutrient absorption and lipid transport in active CeD, with incomplete restoration in the GFD whole-transcriptome cohort. Because most GFD biopsies in that cohort retained histological abnormalities, this finding mostly supports incom-plete recovery in patients with residual mucosal injury. It is also possible that transcripts alone cannot tell use that there if a decrease in nutrient uptake.

Several limitations should be considered. Although imaging-based spatial transcriptomics provides subcellular transcript localization, accurate cell segmentation remains a challenge in the densely packed intestinal epithelium. Intraepithelial lymphocytes are closely interspersed with enterocytes, and section orientation and incomplete cell boundaries can lead to misassigned transcripts. The targeted and whole-transcriptome panels also differed in gene coverage and detection sensitivity, while the distribution of histological recovery differed between cohorts, and that limited more direct cross-panel comparisons. There were also limited number of GFD cases. These biopsies are primarily from archival tissue as it is not customary at Yale to receive a follow-up biopsies, causing large ranges in time between biopsies.

## 4 Acknowledgments

We would like to acknowledge NIH grant P01AI187003 for funding for this project.

## 5 Data and Code Availability

Data will be deposited to GEO or another public repository and code will be made publicly available via github upon publication.

## 6 Author Contributions

K.A. designed, analyzed data, and wrote the manuscript. F.Z, S.A.T, A.M.B. performed research and ran experiments. L.D., L.R. provided metadata for research and samples. R.L, Y.Q, analyzed data. L.K. A.J.M, M.E.R, Y.K, R.A.F. designed research. J.S.P. and E.S. designed research and wrote the manuscript.

## 7 Methods

### 7.1 Study design

#### 6000 Gene Cohort (6K)

The 6K cohort included 25 individuals (32 biopsies): 13 patients with celiac disease (20 biopsies) and 12 controls (12 biopsies). Among the 22 individuals with available clinical data, mean age was 38.4 ± 24.1 years (range 4–85) and 40.9% were female. Celiac patients had a mean age at diagnosis of 46.1 ± 21.1 years (range 12–70; 46.2% female), and controls a mean age of 27.3 ± 25.0 years (range 4–85; 33.3% female; clinical data unavailable for three controls). Seven celiac patients had paired biopsies at diagnosis and on a GFD, taken a mean of 4.1 ± 4.2 years apart (median 2; range 0–12). All 12 graded active celiac biopsies showed villous atrophy: Marsh-Oberhuber 3a (n = 1), 3b (n = 5) and 3c (n = 6). On a GFD, 5 of 7 follow-up biopsies had returned to Marsh-Oberhuber 0, while 2 showed persistent atrophy (Marsh-Oberhuber 3a and 3b). All control biopsies had normal villous architecture (n = 12).

#### Whole Transcriptome Cohort (WTX)

The WTX cohort included 11 individuals (16 biopsies): 6 patients with celiac disease and 5 controls. Mean age was 48.0 ± 17.6 years (range 24–83), and 81.8% were female. Celiac patients had a mean age at diagnosis of 37.0 ± 8.1 years (range 24–49; 83.3% female), and controls a mean age of 61.2 ± 17.2 years (range 39–83; 80.0% female). Active celiac biopsies were Marsh-Oberhuber 3b (n = 1) or 3c (n = 4). On a gluten-free diet, most follow-up biopsies showed incomplete recovery: Marsh-Oberhuber 0 (n = 1), Marsh-Oberhuber 1 (n = 1) and Marsh-Oberhuber 2 (n = 4). All control biopsies were Marsh-Oberhuber 0. Five celiac patients had paired biopsies at diagnosis and on a gluten-free diet, taken a mean of 5.2 ± 5.1 years apart (median 4; range 1–14).

### 7.2 CosMx Experimental Processing

Celiac FFPE tissue microarray (TMA) slides were prepared according to the manufacturer’s protocol for the CosMx Spatial Molecular Imager (SMI) RNA assay (Bruker Corporation). Briefly, slides underwent heat-induced target retrieval by steaming at 99°C for 15 min, followed by tissue permeabilization with 3 *µ*g/mL proteinase K at 40°C for 30 min. Fiducial markers were then applied to the slides at a final concentration of 0.005%.

RNA probes from the Human 6K Discovery (lab) or Whole Transcriptome (WTX) panels (YCGA) were hy-bridized to the tissue sections at 37°C for 16-18 h. Cell segmentation markers included a nuclear stain, CD298/B2M, PanCK/CD45, and CD3. Following hybridization and staining, slides underwent photobleaching using the Configuration C program. Spatial transcriptomic imaging and data acquisition were subsequently performed using the CosMx Spatial Molecular Imager (SMI) platform.

### 7.3 CosMx Data Analysis

#### Data processing and quality control

Cell segmentation was performed in AtoMx, and flat files (expression matrices, cell metadata and transcript coordinates) were exported for analysis in Python with scanpy and squidpy [8, 9].

Cells were retained with *≥* 20 transcripts, *≥* 5 detected genes, *≤* 10% negative-control-probe counts and more than one transcript per detected gene. We removed fields of view with poor quality and samples failing quality review. Each slide was processed separately and the three 6K slides were then merged. After filtering, the 6K cohort comprised 484,361 cells (218.2 million transcripts; 396,432 assigned to a cell type) from 32 biopsies, and the WTX cohort 202,742 cells (103.7 million transcripts) from 16 biopsies.

#### Cell type annotation

Count matrices were denoised and normalized per slide with biwhitened PCA (BiPCA) and the slides were then embedded jointly, so cluster labels were comparable across slides [10]. Cells were clustered with Leiden on this embedding (resolution 1.5), and clusters were annotated manually from canonical markers, marker detection rates relative to negative-probe background, and marker genes. Clusters that could not be assigned confidently, mostly low-depth cells, were labeled unassigned and excluded from cell type–specific analyses. On the 6K panel, Paneth cells were separated from Brunner’s gland cells, which share lysozyme expression and were separated using *PLA2G2A* expression and spatial clustering. The following rule was used to distinguish stem cells from TA cells, where cells within 40 µm of a crypt base ans with local OLFM4 detection at least 1.2-fold the crypt average were labeled stem cells. Villous enterocytes were separated from enterocytes based on *APOA4* expression *≥* 1.

#### Crypt–villus coordinate and tissue compartments

Paneth cells served as crypt-base anchors. For each epithelial cell we computed the distance to the nearest anchor in the same section. Analyses were restricted to 0–400 µm, beyond which this distance no longer tracked the crypt–villus axis. Six sections not oriented along the crypt–villus axis on histological review, and two outlier sections, were excluded from distance-based analyses. Crypt–villus units were defined by assigning each epithelial cell to its nearest crypt and anchors within 30 µm of each other formed one crypt. In each unit we computed the ratio of crypt cells (stem and TA) to villus cells (enterocytes and villous enterocytes). T cells were classified by their ten nearest annotated neighbors within 25 µm: intraepithelial lymphocytes (IELs) when *≥* 50% were epithelial, and lamina propria T cells when *≤* 20% were. Lamina propria cells were non-epithelial mucosal cells 10–75 µm from the nearest epithelial cell, excluding IELs.

#### Differential Expression

Counts were added per biopsy and cell type (pseudobulk; *≥* 10 cells) and analyzed with edgeR quasi-likelihood models and Benjamini–Hochberg was used for FDR [21]. Active disease and GFD were compared with controls adjusting for slide (*∼* group + slide). Paired active and GFD biopsies were compared within patient (*∼* patient + group). GFD Marsh-Oberhuber 0 and not-healed biopsies were compared with controls as separate groups. Genes with FDR *≤* 0.05 and *|* log_2_(FC)*| >* 0.5 were called differentially expressed. Pathway enrichment used clusterProfiler (Gene Ontology biological process) [22].

#### Module scores and depth adjustment

Interferon and MHC modules were curated from the literature (interferon all, type I/III, type II, MHC class I and II), together with an IFN-*γ* response module from IFN-*γ*–treated ileal organoids and the crypt proteome changes of Stamnaes et al [12]. Transcript capture per cell differed between groups, and standard module scores correlated with sequencing depth. We therefore scored modules as depth-adjusted detection. For each gene and cell type, the probability of detecting the gene was modeled on log total transcripts by logistic regression in control cells. A cell’s score was its observed number of detected module genes divided by the number expected for a control cell of the same type and depth, (observed + 1)/(expected + 1), so 1 equals control level. Per-biopsy values were the median of per-cell scores, or the pooled ratio of observed to expected detections where stated, using biopsy–cell type combinations with *≥* 20 cells. Results were compared against scanpy *score_g_enes* and AUCell.

#### Gene Trajectory Inference

Epithelial cells (stem, TA, enterocytes, villous enterocytes) were aggregated into 1,000 metacells. GeneTrajectory was run on genes detected in 2–50% of cells, using a 10-nearest-neighbor graph and 5 diffusion components [17]. Each trajectory’s genes were ordered and divided into five bins, and per-cell bin scores were summarized per biopsy. Gene Ontology enrichment was tested for each trajectory against all analyzed genes.

#### Cell–cell communication

MulitNicheNet was used to infer and prioritize ligand activity and ligand–receptor pairs between T-cell compartments and crypt or villus epithelium [15].

### 7.4 Organoid Experiments

#### Organoid culture and IFN-*γ* Treatment

Human intestinal tissue was collected at Yale New Haven Hospital with informed consent and IRB approval (IRB #2000028360/2000028415; HIC #200025173). Samples were cryopreserved in 10% DMSO + 90% heat-inactivated fetal bovine serum (FBS, Corning).

Patient-derived neonatal ileal organoid lines were generated by crypt isolation from cryopreserved small intestinal tissue following the StemCell Technologies manufacturer’s protocol, adapted from established single LGR5+ stem cell derived intestinal organoid models. Briefly, cryopreserved tissue was washed with 1X PBS (Gibco) and Advanced DMEM/F12 (Gibco, cat#12634010); crypts were dissociated using Gentle Cell Dissociation Reagent (StemCell Technologies, cat#100-0485) on ice for 30 minutes, strained over 70 µm filters, and pelleted (290x, 5 min, 4°C) before embedding in 25 µL Growth-Factor-Reduced Phenol-Free Matrigel (Corning, cat#356231) in 48-well plates (CytoOne, cat#CC7682-7548). Embedded crypts were cultured in IntestiCult Human Organoid Growth Media (StemCell Technologies, cat#06010) supplemented with 1% Penicillin/Streptomycin, Amphotericin B (Gibco), and 10 *µ*M Y-27632 (StemCell Technologies, cat#72304). Initial organoid formation proceeded for 10-20 days (media changed every other day) before first passage. Organoids were maintained at 37°C/5% CO2, passaged every 5-8 days, confirmed weekly mycoplasma-negative (MycoStrip, InvivoGen), and passaged at least three times before use in experiments (including post-thaw recovery for cryopreserved lines).

Three donor lines (de-identified donor IDs 1212, 1214, 1816) were treated with recombinant human IFN-*γ* (R&D Systems, cat. #285-IF-100/CF) at 500 pg/mL for 5 days, with vehicle-treated (Mock) organoids from the same donor lines serving as paired controls. Each donor contributed three Mock and three IFN-*γ*wells (n=3 donors per condition).

#### RNA-sequencing

On day 5 of culture, organoids were collected into Advanced DMEM/F12 and pelleted by centrifugation (800 *× g*, 5 min, 4 *^◦^*C). Cell pellets were stored at *−*80 *^◦^*C until RNA extraction. RNA was extracted using the RNeasy Plus MicroKit (Qiagen, cat#74034), including the DNase I treatment step. RNA concentration and quality were evaluated by Agilent 2100 Bioanalyzer at the Yale Center for Genome Analysis (YCGA). Poly-A selected mRNA cDNA libraries were prepared by YCGA, with library size and concentration quality-controlled on Agilent D1000 ScreenTape system. Libraries were sequenced on Illumina NovaSeq instrument, with a minimum of 25 *×*10^6^ reads per sample (paired-end). Raw reads were quality-assessed with FastQC (v0.12.1) and trimmed/filtered with fastp (v0.23.4) prior to alignment and DESeq2 was used to calculate differential expression [23, 24].

## 8 AI Usage

Claude Code (Anthropic), using the Claude Opus 5 and 5.5 model was used to help write and execute analysis code presented. It was also used to edit portions of the text of this manuscript. No AI tool was used in the design or execution of the experiments, in the generation of the underlying sequencing or histological data, all of which were performed by the authors. All AI-generated code, statistical output, and text were reviewed and verified against the source data by the authors. The authors assume full responsibility for ensuring the integrity and accuracy of AI output presented in this article.

