## Supplementary Tables and Figures for "Persistent but spatially and temporally varying IFN-*γ* responses of enterocytes in celiac disease before and after gluten avoidance"

### S1 Supplementary Figures

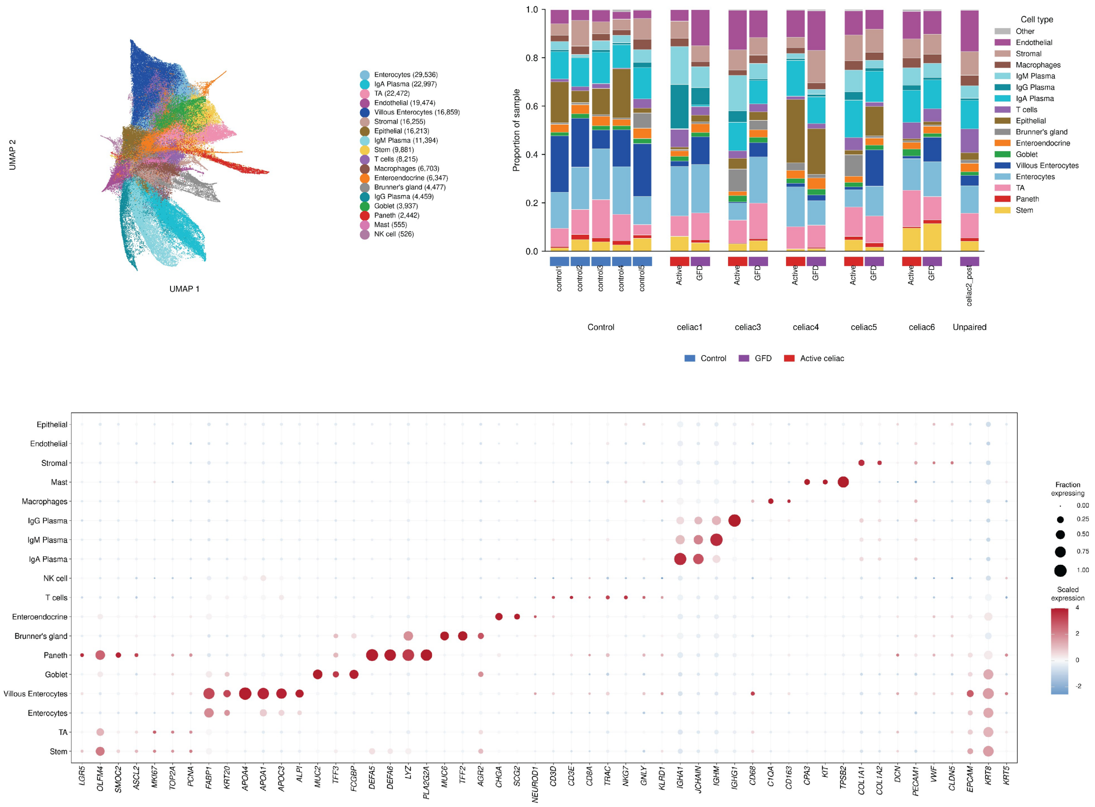


**Figure S1:** Cell-type annotation of the WTX cohort. (a) UMAP of 202,742 cells from 16 duodenal biopsies (5 control, 5 active celiac disease, 6 GFD), colored by cell type. The number of cells of each type is shown in brackets.
(b) Cell-type proportions in each biopsy. Each patient’s active and GFD biopsies are shown side by side, and the colored bar shows the condition. celiac2 has only a GFD biopsy, shown as unpaired. Cell types making up less than 1% of a section on average (mast and NK cells) are combined as ”Other”. (c) Expression of marker genes across cell types. Dot size shows the fraction of cells expressing the gene; color shows mean expression scaled across cell types
e

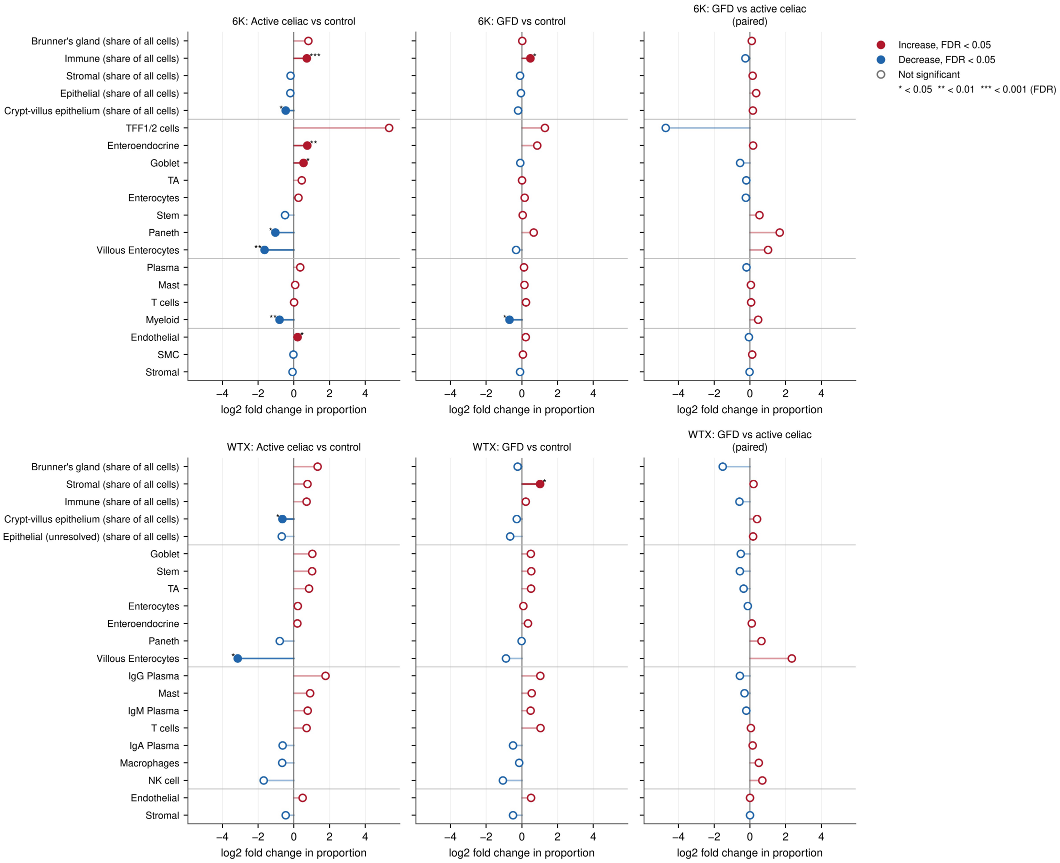


**Figure S2:** Changes in cell-type proportions. Change in the proportion of each cell type in the 6K (top) and WTX (bottom) cohorts. Comparisons are active celiac disease vs control (6K n = 13 vs 12; WTX n = 5 vs 5), GFD vs control (6K 7 vs 12; WTX 6 vs 5), and GFD vs active celiac disease in paired biopsies from the same patients (6K 7 pairs; WTX 5 pairs). The top rows of each panel show each lineage’s share of all cells. The x-axis shows the log2 ratio of mean proportions. Filled points, FDR < 0.05; open points, not significant; * FDR < 0.05, ** < 0.01, *** < 0.001. Per-biopsy proportions were arcsine-square-root transformed and compared by Welch t-test (vs control) or paired t-test (GFD vs active), with Benjamini–Hochberg correction within each contrast and cohort. Cell types are shown as a share of their lineage.

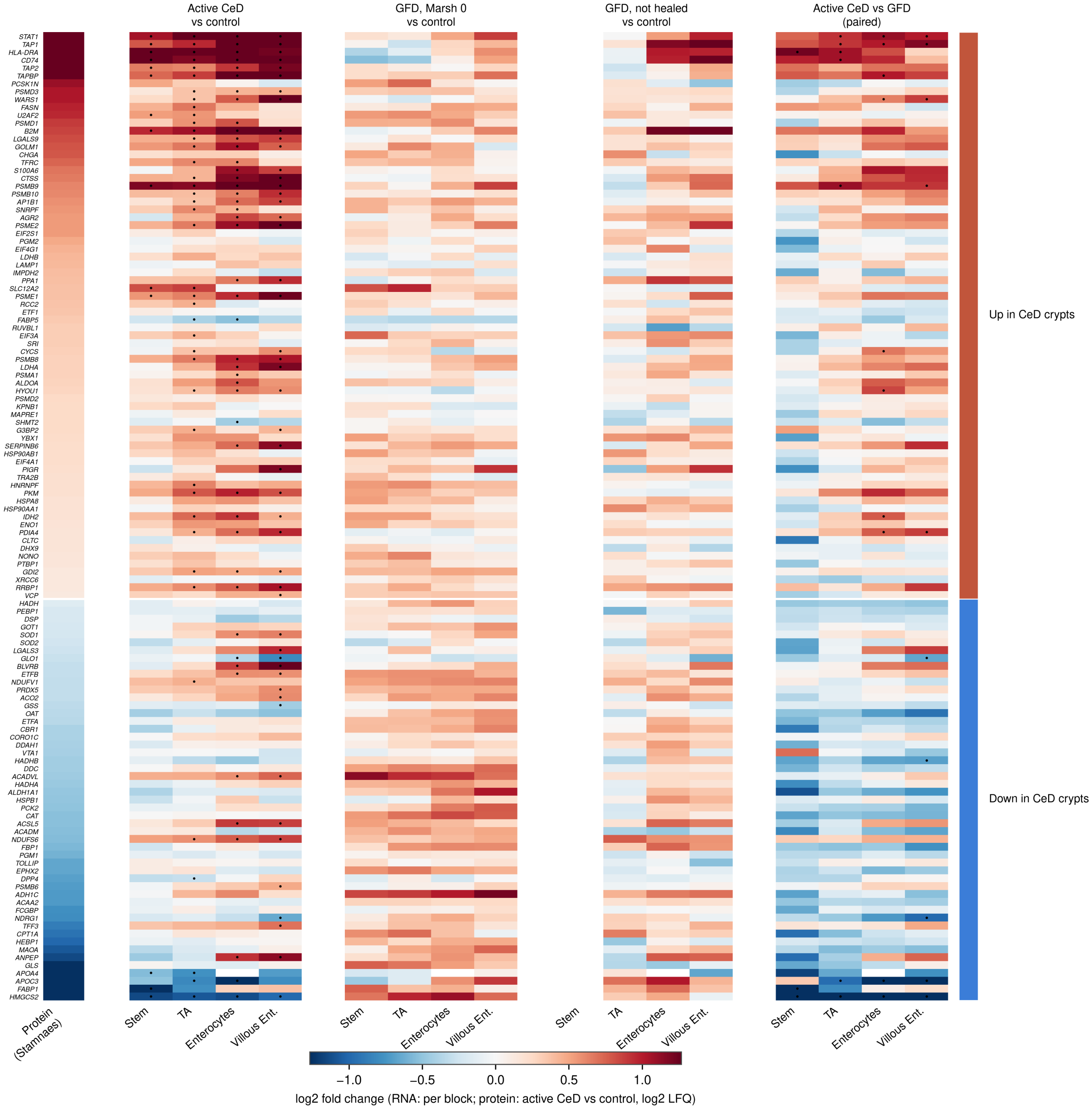


**Figure S3:** RNA changes in 6K epithelial cells for all crypt proteins changed in celiac disease. The heatmap includes all epithelial proteins that Stamnaes et al. (2025) found significantly changed in active celiac disease crypts, ordered by protein fold change (left column, log2 LFQ). The remaining columns show the RNA log2 fold change for each gene in 6K stem, TA, enterocyte and villous enterocyte cells, for active celiac disease, GFD Marsh-Oberhuber 0 and GFD not healed, each compared with control, and for active celiac disease vs GFD in paired biopsies (red, higher at diagnosis). Dots indicate FDR ¡ 0.05.

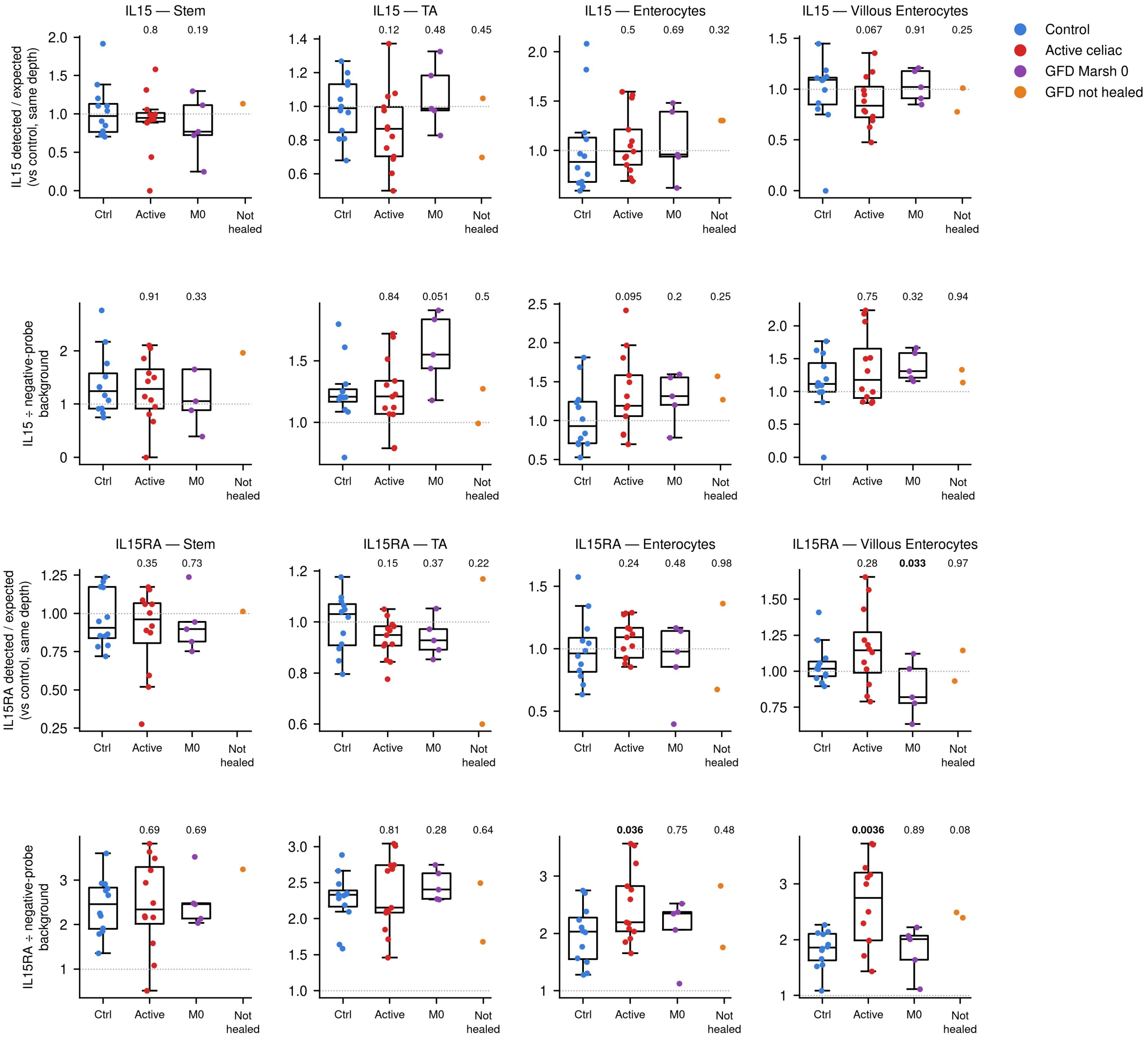


**Figure S4:** IL15 and IL15RA in epithelial cells. IL15 (top two rows) and IL15RA (bottom two rows) in 6K stem, TA, enterocyte and villous enterocyte cells, with each point representing one biopsy. For each gene, the first row shows depth-adjusted detection relative to control cells of the same type and depth, where 1 equals control. The second row shows mean counts per cell divided by the mean count of a negative control probe in the same cells, where 1 means the signal can’t be told apart from background. Numbers above the boxes are permutation p-values for each group compared with control. Two-sided Monte Carlo permutation test on the difference in means (20,000 permutations), each group vs control, uncorrected.
